# Natural variation at the seedling salt-tolerance candidate gene *OsUCIP9* differentially affects protein isoforms encoded by its splice variants in rice

**DOI:** 10.64898/2026.12.14.774023

**Authors:** Jingwen Wang, Ming Gao, Yue Dong, Bi Zhang, Yiheng Zhang, Kairong Duan, Songrui Liu, Hao Xu, Donghua Ma, Zilan Jiao, Min Chen, Lei Tian

## Abstract

Seedling salt tolerance varies among rice (*Oryza sativa*) subpopulations, but the associated natural variants and their effects on gene products remain unclear. A genome-wide association screen detected 7 lead single-nucleotide polymorphisms. The lead variant at chromosome 4 position 20,338,400 lies in the *OsUCIP9* promoter. Its A allele was enriched in *AUS* rice and associated with greater seedling salt tolerance within *AUS*. *OsUCIP9* had the highest two-stage trajectory score among scorable genes in the 7 intervals, based on successive branches through the ancestor shared by *AUS* and a wild rice group. Long- and short-read sequencing supported an unannotated splice acceptor that yields a candidate transcript with a coding sequence 6 nucleotides shorter than that of the annotated short transcript. The ratio of long to short transcripts shifted in opposite directions in 2 leaf datasets under salt treatment, while both transcript classes increased in abundance in roots. The predicted isoforms share a hydrolase-like core and differ in membrane targeting and amino-terminal assembly potential. Simulations revealed differences in local solvent exposure and hydration between models of the mature short isoforms. A naturally occurring 4-base deletion in *AUS* shifts the reading frame and introduces a stop at codon 5 in the short transcripts, leaving the main coding sequence of the long transcripts intact. A haplotype shared by wild and *AUS* rice may have persisted through domestication. The results identify variants and splice products for testing their contribution to salt adaptation.

## Introduction

Soil salinity limits crop growth, and salt tolerance is a complex trait shaped by ion uptake and distribution and by trade-offs with growth (van Zelm et al. 2020). Differences in such adaptive traits among crop accessions largely reflect natural alleles retained through domestication and local adaptation. Different lineages of Asian cultivated rice (*Oryza sativa* L.) acquired domestication alleles from geographically distinct wild rice populations (Jing et al. 2023). The *AUS* genome is more divergent from *Indica* than previously recognized, *AUS* may have a domestication history distinct from those of *Indica* and *Japonica*, and alleles conferring tolerance to submergence and phosphorus deficiency were first identified in *AUS* accessions (Schatz et al. 2014). Standing variation in wild rice can be recruited stepwise into the environmental adaptation of cultivated rice during domestication (Li et al. 2021). Allele-frequency differences among rice groups may therefore reflect not only lineage history but also functional differences tied to local adaptation. Explaining such differentiation requires determining how the retained variants alter what a gene produces.

Genome-wide association studies (GWAS) can map variation in salt tolerance to candidate intervals (Lv et al. 2022) but rarely reveal which gene product the variants within an interval affect. Alternative splicing alters transcript structure and can change the encoded protein. In rice, cis-acting variants affect the splicing of 833 genes in leaves and 1,230 genes in panicles, and in about a quarter of these genes, splicing alters, removes, or adds functional domains (Zhang et al. 2024). Genetic effects on splicing also contribute to complex-trait variation largely independently of genetic effects on expression (Qi et al. 2022). The consequence of a variant further depends on which transcripts carry it and on their expression levels (Cummings et al. 2020), and alleles that change splicing products can become differentiated among rice groups through selection (Yu et al. 2018). Natural variation can thus alter the functional output of splicing without altering splicing itself.

Resolving splicing products requires knowing which full-length transcripts a gene produces and how their relative usage changes across conditions. Short-read RNA sequencing (RNA-seq) provides high depth across many samples and detects splice junctions sensitively, but assembling complete isoforms from short fragments remains unreliable, and transcript-level estimates vary widely among methods (Steijger et al. 2013). Long-read sequencing spans entire transcripts, allowing full-length isoforms to be reconstructed and structures missing from reference annotations to be discovered (Kabza et al. 2024); in 10 rice cultivars, about 40% of long-read transcripts were absent from the Nipponbare reference annotation (Schaarschmidt et al. 2020). The 2 data types are complementary: long reads define transcript structures, whereas short reads, available from many public transcriptomes, quantify how those structures are used across tissues, NaCl concentrations, and sampling times. Once these splice products are identified, their coding sequences can be compared to assess how splicing differences could alter protein structure.

Alternative splicing can alter the localization and physiological roles of protein isoforms. Splice isoforms can retain the same activity yet localize to different membranes and serve different physiological roles (Remy et al. 2013), and N-terminal differences can relocate the same reaction to another subcellular compartment (Linnenbrügger et al. 2022). Weak multivalent interactions among intrinsically disordered regions drive condensation above a threshold concentration; because condensation is sensitive to osmolarity and molecular crowding, it can respond directly to hyperosmotic stress (Emenecker et al. 2021; Wang et al. 2022; Wang Z et al. 2024). Conformational switching near the active site can determine catalytic efficiency, and active-site water dynamics govern product release (Palayam et al. 2024; Kim JK et al. 2025). Splicing can thus change where a protein acts, how it assembles, and which substrates it engages without altering its catalytic core; when genetic background shapes these properties, the resulting combination of splicing products may contribute to differences in salt tolerance. Structural modeling can help assess the effects of small sequence differences between isoforms. Atomic-level structures can now be predicted directly from sequence at scale (Lin et al. 2023), and alternative conformational states of a protein can be predicted and validated experimentally (Wayment-Steele et al. 2024). Predicted local backbone and side-chain conformations can differ from experimental structures (Terwilliger et al. 2024). Molecular dynamics (MD) simulations follow conformational change over time at atomic resolution (Hollingsworth and Dror 2018), extending static models to differences in local solvent exposure, hydration, and contacts.

*OsUCIP9* (LOC4335776; LOC_Os04g33590) was named in a yeast two-hybrid screen for proteins that interact with the rice ubiquitin-conjugating enzyme OsUBC26 (Liu et al. 2021). The gene lies within a seedling salt-tolerance association interval on chromosome 4, and its long and short protein isoforms share a predicted hydrolase-like core but differ at the N terminus. Here, we focused on a local *OsUCIP9* haplotype background that is enriched in *AUS* and shared with wild rice. Integrating population genetics, short- and long-read transcriptomics, protein structure prediction, and MD simulations, we examined how natural variation affects the coding capacity and potential functions of salt-responsive splice products.

## Materials and methods

### Rice accessions, salt treatment, and data sources

#### Rice accessions and phenotyping

We grew seedlings in floating hydroponic culture (Chen et al. 2026) in a naturally lit greenhouse at Ningxia University’s National University Science Park, China (38.50°N, 106.14°E), in July 2023 and July 2024. At 14 days after germination, seedlings received full-strength Yoshida solution with 0 or 125 mmol L^−1^ NaCl (3 replicates of 20 seedlings per accession and treatment). At the day-7 assessment, we scored individual seedlings for leaf rolling on a 1–9 scale, with higher salt tolerance scores (STS) indicating less rolling (Tian et al. 2011). For each accession, we randomly selected 6 seedlings to measure plant height, shoot fresh weight, and shoot dry weight under salt and control conditions. We calculated relative values for these 3 traits as salt-to-control ratios. The association screen used the archived adjusted STS values. The recorded endpoint assessments span 7–7.5 days of salt treatment. Supplementary Table 1 lists accession records, rounded STS values, and the control and salt-treatment measurements used in the phenotype comparisons.

#### Public datasets

For GWAS, we used genotypes from the 700K High Density Rice Array (HDRA 6.4) (McCouch et al. 2016), and for population genetic analyses we used ECOGEMS (Yao et al. 2019). For haplotype-group comparisons, we matched Bangladesh-176 phenotypes to genotypes from the 3,000 Rice Genomes Project (Wang et al. 2018; Alam et al. 2021). Nipponbare short reads came from 9 RNA-seq BioProjects (P1–P9) in the NCBI Sequence Read Archive (Luo et al. 2019; Zheng et al. 2019; Liu et al. 2020; Deng et al. 2022; Xing et al. 2024; Duan et al. 2025; Qian et al. 2025; Sun et al. 2026), and long reads from 2 PacBio Iso-Seq projects (Schaarschmidt et al. 2020; Zhou et al. 2023). Supplementary Table 2 lists sequencing run accessions, short-read treatment and sampling metadata, and the circular consensus reads supporting the alternative splice junction.

### Population structure, GWAS, and candidate gene screening

#### Genotype filtering and population structure

The GWAS used 276 records with matched phenotypes and HDRA 6.4 genotypes. Table 1 summarizes 297 phenotypic records. The specified marker quality-control thresholds were minor allele frequency >0.05 and call rate >0.90. The GWAS tested 404,838 single-nucleotide polymorphisms (SNPs) on the Nipponbare IRGSP-1.0 assembly (Kawahara et al. 2013). For population structure analyses, we pruned HDRA 6.4 SNPs for linkage disequilibrium (LD) using PLINK v1.9 (Chang et al. 2015). We used the same LD-pruned SNP set for principal coordinate analysis (PCoA) based on allele-sharing genetic distances (Supplementary Figure 1 in Supplementary File 2) and for approximate maximum-likelihood tree inference with FastTree 2 (Price et al. 2010). The tree was visualized in iTOL (Letunic and Bork 2024).

**Table 1.** Descriptive statistics of seedling salt tolerance scores across rice groups.

| **Rice group** | ***n*** | **Minimum** | **Maximum** | **Mean** | **SD** | **Variance** | **CV (%)** |
|---|---|---|---|---|---|---|---|
| Temperate *Japonica* (TEJ) | 74 | 1.60 | 7.40 | 5.03 | 1.56 | 2.43 | 31.01 |
| Tropical *Japonica* (TRJ) | 77 | 1.60 | 7.30 | 3.70 | 1.44 | 2.06 | 38.84 |
| Admixed *Japonica* (ADMIX_J) | 14 | 2.40 | 6.70 | 4.39 | 1.51 | 2.27 | 34.26 |
| *Indica* (IND) | 61 | 2.00 | 7.20 | 4.62 | 1.45 | 2.09 | 31.27 |
| Admixed *Indica* (ADMIX_I) | 9 | 2.50 | 6.70 | 4.26 | 1.81 | 3.27 | 42.48 |
| *AUS* | 50 | 1.50 | 7.30 | 4.23 | 1.82 | 3.30 | 42.96 |
| *Aromatic* (ARO) | 12 | 1.80 | 7.30 | 4.70 | 1.47 | 2.17 | 31.35 |
| Overall | 297 | 1.50 | 7.40 | 4.40 | 1.62 | 2.61 | 36.75 |

*n*, number of phenotypic records; SD, standard deviation; CV, coefficient of variation.

#### Association and local LD

We tested SNP associations with STS using a general linear model in rMVP with the first 3 genetic principal components as covariates (screening threshold − log_10_(*P*) > 5) (Yin et al. 2021). We calculated partial *R*^2^ from the SNP effect estimate divided by its standard error (*t*) and 271 residual degrees of freedom (Cinelli and Hazlett 2020). We used a nominal screening threshold of P < 10⁻⁵ to define candidate intervals for follow-up analyses. The single-marker P values reported for this screen are unadjusted.

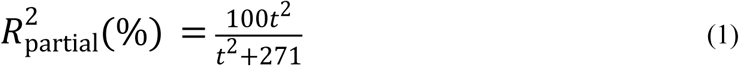

We estimated LD in the 276 matched GWAS records as the squared Pearson correlation (*r*^2^) between allele dosages using jointly called genotypes. We used unphased LD clumping in PLINK 2.0 to identify lead SNPs (*P* < 10^−5^), with a 250-kb radius and *r*^2^ > 0.2. The outermost positions of the lead SNP and its clumped markers with *P* < 0.01 defined each candidate interval (Table 2). Using the same calculation in 167 *AUS* accessions genotyped with HDRA 6.4, we estimated *r*^2^ between the lead SNP and each GWAS marker at 20.10–20.60 Mb on chromosome 4. We defined the local strong-LD interval by the outermost markers (Pers et al. 2015) with *r*^2^ > 0.6 to the lead SNP (Ma et al. 2016). We estimated genome-wide LD decay in the GWAS panel by binning marker pairs by physical distance (Supplementary Figure 2 in Supplementary File 2).

**Table 2.** Association signals and candidate intervals for seedling salt tolerance.

| **Lead SNP** | **Chr.** | **Position (bp)** | **Alleles Ref/Alt** | **MAF** | **Nominal *P* value** | **Partial *R*<sup>2</sup> (%)** | **Candidate interval (bp)** | **Width (kb)** | ***N*** |
|---|---|---|---|---|---|---|---|---|---|
| SNP-4.12154148 | 4 | 12163438 | G/A | 0.17 | 8.32 × 10<sup>−6</sup> | 7.08 | 12094616–12407015 | 312.399 | 373 |
| SNP-4.20166443 | 4 | 20338400 | G/A | 0.12 | 9.14 × 10<sup>−6</sup> | 7.02 | 20243739–20497061 | 253.322 | 302 |
| SNP-6.1570779 | 6 | 1571779 | G/A | 0.17 | 6.53 × 10<sup>−6</sup> | 7.24 | 1460050–1804604 | 344.554 | 367 |
| SNP-6.6334712 | 6 | 6335712 | A/T | 0.39 | 7.34 × 10<sup>−6</sup> | 7.16 | 6086615–6573895 | 487.280 | 518 |
| SNP-6.15597345 | 6 | 15598344 | C/T | 0.29 | 9.54 × 10<sup>−6</sup> | 6.99 | 15350556–15839431 | 488.875 | 645 |
| SNP-10.21336811 | 10 | 21408335 | C/T | 0.16 | 7.52 × 10<sup>−6</sup> | 7.15 | 21382449–21613159 | 230.710 | 199 |
| SNP-11.6376331 | 11 | 6380580 | A/C | 0.06 | 3.40 × 10<sup>−7</sup> | 9.17 | 6233646–6540321 | 306.675 | 467 |

Positions and interval endpoints use HDRA 6.4 marker coordinates. Partial *R*<sup>2</sup> was calculated using Eq. 1. *N* counts the other markers in each candidate interval with estimable LD with the lead SNP.

### Population history reconstruction and two-stage trajectory scoring

We concatenated imputed biallelic SNP calls (0/1) within MSU7 gene bodies in physical order on Nipponbare IRGSP-1.0. Each observed within-gene marker combination defined a state, with unobserved combinations pooled as OTHER. Of 2,058 ECOGEMS accessions (Yao et al. 2019), 1,917 supplied counts for *AUS*, *Indica*, temperate and tropical Japonica, and the wild rice groups Or-I, Or-II and Or-III. The remaining 141 supplied donor templates for estimating the reference distribution *q_g_* by template copying (Li and Stephens 2003) (Supplementary File 1, S1).

We inferred an unrooted population tree from pairwise *F*_2_ distances calculated from markers outside chromosome 4. We also estimated reference branch lengths from those markers and evaluated a root on each of the 11 edges. For gene *g* in population *j* (sample size *N_j_*), *Y_gj_* and *p_gj_* are state count and frequency vectors. The root prior has shared concentration *α*. On a positive-length branch *b* = (*u*, *v*) of history *r*, frequencies followed neutral Wright–Fisher (WF) diffusion (Kingman 1982; Ethier and Griffiths 1993).

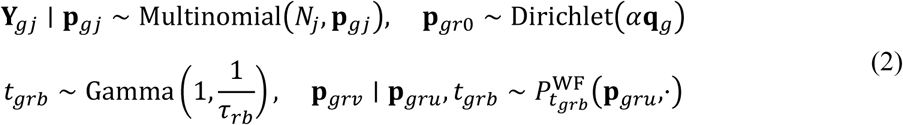

Each positive-length branch had an independent drift time *t_grb_* shared by all states. In the shape–rate parameterization, the gamma mean *τ_rb_* was the reference length multiplied by a split-specific scale. Zero-length branches inherited parental frequencies. We estimated marginal likelihoods by sequential Monte Carlo using the Wright–Fisher transition probabilities in Supplementary File 1 (S2). For scoring, we reweighted archived particles with the branch settings and ancestral concentration fixed at their fitted values (Dempster et al. 1977). We combined each history’s marginal likelihood with the root prior for the training fold to calculate posterior weights *w_gr_* across histories. The reweighted particles gave posterior mean frequencies *p̄_grvk_* for state *k* at node *v* (Supplementary File 1, S2–S4).

We scored 2 successive branches, the first leading to the common ancestor of *AUS* and Or-I and the second from that ancestor to the *AUS* population (Supplementary File 1, S5). The branch total variation (TV) distance, *A_grb_*, compares posterior mean state frequencies at parent and child nodes. Let *U_gr_* and *V_gr_* denote TV on the ancestral and terminal branches, respectively, and *B_gr_* cumulative TV from the root to the start of the first branch. Each branch’s TV was expressed as a share of cumulative TV to its endpoint.

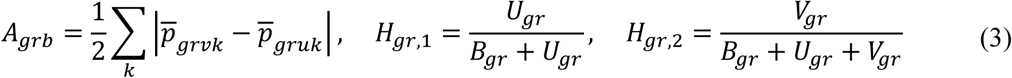

For each held-out chromosome, we estimated the root prior by maximizing the composite marginal likelihood on 6 training chromosomes and used 5 other chromosomes for calibration. Training medians of log*L_g_*, log(1 + *M_g_*) and log*S_g_* defined 8 strata, where *L_g_* is gene-body length, *M_g_* marker count and *S_g_* posterior-weighted tree-wide TV. For stage *a* and history *r*, *μ_a_*_,*r*,ℓ(*g*)_ and *σ_a_*_,*r*,ℓ(*g*)_ are the training mean and standard deviation of the stage share in stratum ℓ(*g*).

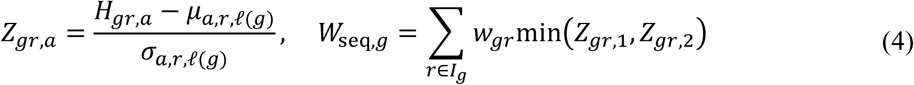

Histories in *I_g_* supported both directed branches, with positive denominators in Eq. 3 and estimable scores at both stages. Their posterior weights were estimated across all 11 rooted histories. Marker-bearing genes with no eligible history scored 0. We excluded genes without markers and ranked the rest by decreasing *W*_seq_, both genome-wide and within the candidate set. Candidate genes had gene bodies overlapping at least 1 of the 7 GWAS intervals in Table 2 after extending each interval by 2 kb at both ends (Supplementary File 1, S5–S6).

### Local variation, population differentiation, and phenotypic associations

#### Allelic and phenotypic comparisons

For each rice group in the HDRA 6.4 panel, we estimated allele frequencies at the chromosome 4 lead SNP from A and G counts among called genotypes (forward strand, G reference). In 44 *AUS* accessions with matched phenotypes, we formed the A_HDRA 6.4_ and G_HDRA 6.4_ groups by allele at the chromosome 4 lead SNP. The subscript identifies the source of the genotypes. We compared the groups by two-sided Welch’s *t*-tests for STS (primary trait) and salt tolerance indices (STIs, ratios of batch-adjusted salt-treated to control values) for shoot dry weight, plant height and shoot fresh weight (secondary traits). The 3 secondary comparisons are reported with nominal P values.

#### Population differentiation and haplotypes

In ECOGEMS, we compared the frequency of the A state at the lead SNP in *AUS* with that in wild rice, *Indica*, temperate *Japonica* and tropical *Japonica* using two-sided Fisher’s exact tests with Bonferroni correction across the 4 comparisons. Within the chromosome 4 *AUS* LD region (20,291,001–20,358,932 bp), we estimated Hudson’s *F*_ST_ (Bhatia et al. 2013) and SNP-based diversity (*D*_SNP_) from imputed biallelic ECOGEMS genotypes in 20-kb windows every 5 kb. *D*_SNP_ is the window mean of the finite-sample-corrected expected pairwise allelic differences at individual SNPs. Equation 5 compares wild rice with *AUS* on a base-2 log scale.

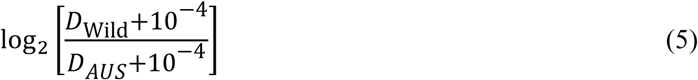

We smoothed chromosome-wide profiles with a centered mean over 51 nonoverlapping 20-kb windows. Add-1 empirical tests used 10,000 length-matched chromosome 4 regions, excluding regions missing the statistic tested. We used the upper tail for pairwise *F*_ST_ and the diversity ratio (Eq. 5) and the lower tail for *AUS* diversity.

We defined ECOGEMS haplotypes using the lead SNP and 11 markers ranked by LD with it in cultivated accessions (state frequency 0.05–0.95, spacing ≥2 kb). Excluding the lead SNP, we compared each *AUS Hap13*_ECOGEMS_ carrier’s mean normalized Hamming distance to wild carriers of the same haplotype with its distance to 5 reference groups (one-sided Wilcoxon signed-rank tests with Bonferroni correction). The minimum-spanning network used mismatch counts and included haplotypes with ≥15 carriers or with ≥3 carriers and ≤2 mismatches to *Hap13*_ECOGEMS_.

#### Haplotype groups in the Bangladesh-176/3K panel

We analyzed 73 *AUS*/*Boro* accessions with complete salt and control measurements for 6 traits. Homozygous-reference and missing genotypes formed the reference class, and heterozygous and homozygous-alternative genotypes the alternative-carrier class. We grouped accessions by their joint genotypes at the 10 markers (7 SNPs and 3 indels) with minor-state frequencies ≥5%. We named profiles with ≥5 carriers *Hap1*_3K_–*Hap3*_3K_ in decreasing frequency and pooled rarer profiles. The subscript 3K refers to the 3,000 Rice Genomes Project genotypes matched to Bangladesh-176 phenotypes. For each accession and trait, we calculated the log response ratio (LRR) from salt-treated (*ȳ*_salt_) and control (*ȳ*_control_) means.

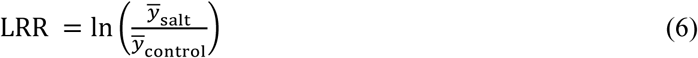

We compared the 2 largest haplotype groups (*Hap1*_3K_, *Hap2*_3K_) by Welch’s *t*-tests with Benjamini–Hochberg (BH) correction across 6 traits. Within-group bootstrap resampling (20,000 replicates) gave 95% percentile confidence intervals for *Hap2*_3K_−*Hap1*_3K_ mean differences (Efron 1979).

### Transcript identification and quantification

#### Transcript models and splice evidence

We used 3 RefSeq transcripts on chromosome NC_089038.1 (assembly GCF_034140825.1): X1 (XM_066309595.1), X2 (XM_066309596.1) and X3 (XM_015781289.3) (O’Leary et al. 2016). We constructed the candidate ΔPQ transcript model from X3 using the splice acceptor at 20,728,432, which excludes bases 20,728,426–20,728,431. After trimming and alignment of 79 paired-end libraries with fastp and STAR, we counted uniquely mapped reads spanning junctions that distinguish X1 from X2 at a 39-nt segment and X3 from ΔPQ in the coding region. We assessed support for both events using PacBio junction chains and competitive remapping of raw reads (Supplementary File 1, S7).

#### Transcript abundance

We quantified all 4 transcripts with Salmon 1.10.2 (Patro et al. 2017; Srivastava et al. 2020). Within each library, we divided each transcript’s abundance in transcripts per million (TPM) by the sum for the 4 transcripts.

### Differential transcript usage and joint modeling of abundance and composition

#### Differential transcript usage

Within each BioProject, we compared treatment and control libraries using DRIMSeq 1.34.0 in R 4.4.3. We rounded tximport 1.34.0 scaledTPM counts, retained genes with ≥10 counts and transcripts with ≥5 counts in at least 2 libraries each, and tested genes with at least 2 retained transcripts. Treatment group was the predictor, with dose–time combinations defining groups when both varied. We screened genes and tested their transcripts with stageR 1.28.0 at *α* = 0.05 (Nowicka and Robinson 2016; Soneson et al. 2016; Van den Berge et al. 2017).

#### Joint abundance–composition models

For X1, X2 and X3, we estimated depth-normalized total gene RNA abundance *G* from gene counts and transcript proportions *p_i_* from junction counts and Salmon estimates. Model-estimated transcript abundance was

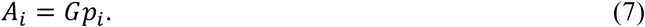

Gene counts followed a negative binomial model with a library-depth offset. The 2 beta-binomial models estimated the X3 fraction among X1-, X2- and X3-specific junction reads and the X1 fraction among X1- and X2-specific reads. The Gaussian model used the 2 Salmon log ratios 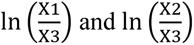 with uncertainty estimated from Gibbs samples. For each posterior draw, we calculated the treatment–control difference within a project for each of 2 transcript log ratios, long versus short and X1 versus X2.

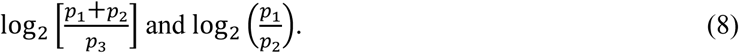

We fitted trajectories for fixed-dose series with at least 3 time points. A separate condition-level model estimated within-project treatment effects using time-matched controls where available. We report posterior medians and 94% equal-tailed credible intervals (Supplementary File 1, S7).

### RNA sequence features and candidate RNA-binding protein analysis

#### RNA structure

We defined upstream open reading frames (uORFs) from an upstream AUG to its first in-frame stop and classified them by overlap with the main coding region. At 25 and 37 °C and 1.021 mol L⁻¹ salt, ViennaRNA 2.7.2 predicted full-length minimum-free-energy and centroid structures, base-pairing probabilities and structures in 241-nt windows centered on splice events. RNAplfold used W = 200, L = 150 and u = 30 nt (Bernhart et al. 2006; Lorenz et al. 2011). We calculated the opening free energy *ΔG*_open_ = *G*_constrained_ −*G*_unconstrained_ as the change in ensemble free energy when constraining the 10 shared nucleotides on each side of a splice event to remain unpaired in the full-length model. Differences in opening free energy were calculated as X2 − X1 and ΔPQ − X3.

#### Candidate RNA-binding proteins

We scanned the X1-specific 39-nt segment with experimentally supported CisBP-RNA build 2.00 motifs (Ray et al. 2013). In 6 P7 shoot libraries (0 mM NaCl at 0 h and 200 mM at 6 h), we retained candidate RNA-binding proteins (RBPs) if the motif log-odds score was ≥6 and the encoding gene was expressed at ≥1 TPM in at least 2 libraries. Across libraries, we tested the association between the X1/X2 log ratio *B*_12_ and log-transformed expression of each candidate RBP gene, *E*_RBP_.

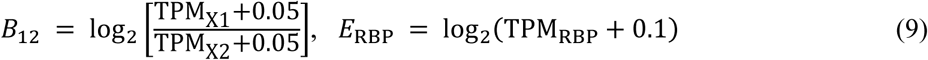

We used two-sided exact Kendall tests and applied the Benjamini–Hochberg correction across candidate RBPs. For *SC35* (OS08G0486200, LOC4345884), we tested trends in expression and the X1/X2 log ratio across 1, 3 and 6 h using Kendall *τ*_b_ and all 1,680 assignments of the time labels (3 libraries per time point). We tested gene expression against the log ratio in the same 9 libraries with a two-sided exact Kendall test and applied BH correction to the 3 tests together. DESeq2 1.46.0 compared gene expression between the 6-h salt treatment and control in P7 (Love et al. 2014).

### Protein features, structure prediction, and molecular dynamics

#### Variant consequences and protein prediction

We mapped IRGSP-1.0 variants to each transcript using cDNA–genome coordinates, verified the reference alleles, and translated the altered coding sequences to identify frameshifts and premature stops. We used FuzDrop to predict the probability of spontaneous liquid–liquid phase separation, SignalP 6.0 to predict signal peptides, and InterPro to annotate protein domains (Hardenberg et al. 2020; Teufel et al. 2022; Paysan-Lafosse et al. 2023). We aligned long and short isoforms using a 193-residue offset and calculated Kyte–Doolittle hydropathy in 19-residue windows (Kyte and Doolittle 1982). We predicted structures with ESMFold and ligand-binding pockets with P2Rank 2.5.1 (Krivák and Hoksza 2018; Lin et al. 2023).

#### Molecular dynamics simulations

For the predicted mature forms of X3 (residues 39–363) and ΔPQ (39–361), we ran 3 300-ns trajectories per protein in explicit solvent from its respective structural model, using independently generated initial velocities (GROMACS 2025.3) (Abraham et al. 2015).

#### Trajectory comparisons

We compared 150–300-ns means for the 6 prespecified endpoints (Fig. 5a, d–h) using exact two-sided permutation tests, with trajectories as independent units and BH correction across endpoints. In the exploratory 175–225 ns window, we summarized 9 measures and report unadjusted *P* values for the 6 prespecified endpoints (Supplementary File 1, S8).

### General statistical procedures and visualization

Unless otherwise specified, tests were two-sided, with BH correction within each family of tests (Benjamini and Hochberg 1995). We plotted the data with rMVP, ggplot2, LDheatmap, and custom R and Python scripts (Shin et al. 2006; Wickham 2010; Yin et al. 2021).

## Results

### Population structure, association mapping, and ranking of candidate genes

The major phylogenetic branches corresponded broadly to the temperate *Japonica*, tropical *Japonica*, *Indica*, and *AUS* groups in the HDRA 6.4 panel, with admixed accessions distributed among these branches (Fig. 1a). Principal coordinate analysis broadly separated the 2 *Japonica* groups from *Indica* and *AUS* along the first coordinate. The second coordinate distinguished temperate and tropical *Japonica*, and the third separated *Indica* from *AUS* (Supplementary Figure 1 in Supplementary File 2). Seedling salt tolerance scores (STS) ranged from 1.50 to 7.40 across 297 phenotypic records, with a mean of 4.40 and a bimodal distribution (Fig. 1b and Table 1). A genome-wide association study (GWAS) of 404,838 SNPs in 276 HDRA 6.4 records with matched genotypes and phenotypes identified 7 SNPs at the screening threshold (*P* < 10^−5^), with 2, 3, 1, and 1 on chromosomes 4, 6, 10, and 11, respectively (Fig. 1c). Partial *R*^2^ ranged from 6.99% to 9.17%. The strongest association was at SNP-11.6376331 on chromosome 11 (*P* = 3.40 × 10^−7^, Table 2). No marker passed the Bonferroni threshold of 0.05/404,838. In the GWAS panel, mean *r*^2^ declined with physical distance between SNPs, from 0.206 in the shortest distance bin to 0.089 in the longest, with half-decay in the 50 to <100 kb bin (Supplementary Figure 2 in Supplementary File 2).

**Figure 1.**
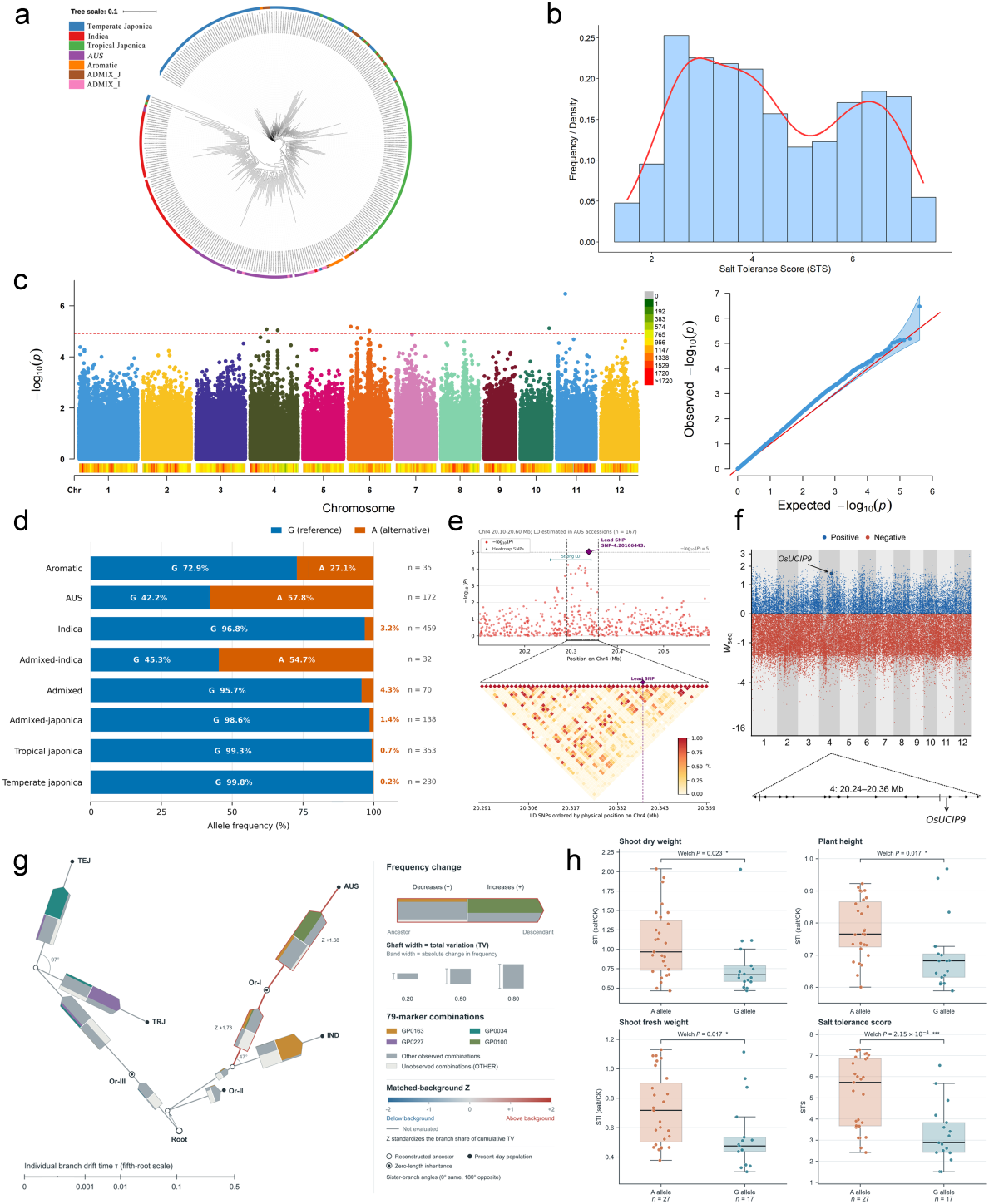
Association mapping of seedling salt tolerance and ranking of candidate genes in rice. (a) Population tree of the HDRA 6.4 accessions. (b) Distribution of seedling salt tolerance scores. (c) Manhattan and quantile–quantile plots of the GWAS. The dashed line marks the screening threshold. (d) Lead-SNP allele frequencies by group. (e) Regional association and pairwise LD on chromosome 4. (f) Genome-wide two-stage trajectory scores. (g) Branchwise changes in 79-marker combination frequencies at *OsUCIP9* in the highest-weight history. (h) Salt tolerance scores and growth-trait indices in *AUS* by lead-SNP allele. Alt text: A tree and histogram show population clusters and a bimodal distribution of salt tolerance scores. The A allele at the chromosome 4 lead SNP is common in *AUS*. Markers in strong linkage disequilibrium with the lead SNP flank it. *OsUCIP9* scores near the upper end of the genome-wide distribution. On the terminal *AUS* branch, GP0100 increases and GP0163 decreases. Box plots show higher salt tolerance scores and growth-trait indices in the A_HDRA 6.4_ group than in the G_HDRA 6.4_ group.

The lead SNP for the chromosome 4 signal at 20.338 Mb was SNP-4.20166443 (*P* = 9.14 × 10^−6^, partial *R*^2^ = 7.02%). In the HDRA 6.4 panel, the A-allele frequency based on allele copy counts was 57.8% in *AUS* (199/344) and 27.1% in *Aromatic* rice (19/70). Its frequency ranged from 0.2% to 3.2% across *Indica* and the 2 *Japonica* groups (Fig. 1d). In 167 *AUS* accessions, 23 SNPs were in strong LD with the lead SNP (*r*^2^ > 0.6). The outermost markers were at 20,255,733 and 20,343,256 bp on chromosome 4 (Fig. 1e).

Using the population tree inferred from markers outside chromosome 4, we scored how strongly changes in within-gene marker-combination frequencies were concentrated on 2 successive branches relative to matched background genes. The first branch led to the common ancestor of *AUS* and Or-I, and the second led from that ancestor to the *AUS* population. *OsUCIP9* had the highest two-stage trajectory score among the 351 scorable candidates from the 7 GWAS intervals (*W*_seq_ = 1.565, Fig. 1f, scoring methods and calibration in Materials and methods, Supplementary File 1, and Supplementary Figures 3–7 in Supplementary File 2). In the reconstruction with the highest posterior weight (75.57%), each of the 2 branches accounted for a greater share of the cumulative change in genetic composition up to its endpoint than the corresponding branch in matched background genes (*Z = +1.73 and +1.68*, respectively, Fig. 1g). GP0163 showed the largest increase among the 79-marker combinations on each sister branch leading to *Indica* and to the common ancestor of *AUS* and Or-I. On the terminal *AUS* branch, GP0163 declined and the estimated frequency of GP0100 rose from 5.00% to 51.11% (Supplementary Figure 8 in Supplementary File 2). GP0034 increased on the temperate *Japonica* branch and decreased on the tropical *Japonica* branch, with the reverse pattern for GP0227 (Fig. 1g).

Among the 44 *AUS* accessions in the GWAS, those in the A_HDRA 6.4_ group at the chromosome 4 lead SNP had significantly higher mean STS than those in the G_HDRA 6.4_ group (5.20 versus 3.30, *n* = 27 and 17, respectively, Welch’s *t* test *P* = 2.15 × 10^−4^). The A_HDRA 6.4_ group also had higher salt tolerance indices for shoot dry weight, plant height, and shoot fresh weight, with all 3 differences significant at the nominal 0.05 level (*P* = 0.023, 0.017, and 0.017, respectively, Fig. 1h).

### An *OsUCIP9* haplotype shared with wild rice is enriched in *AUS*

In the ECOGEMS rice genotype dataset, the A state at the lead SNP was common in *AUS* (41/71) and rare or absent in *Indica*, temperate *Japonica*, and tropical *Japonica*. The A state was significantly less frequent in wild rice than in *AUS* (88/446, Bonferroni-adjusted *P* = 6.18 × 10^−10^, Fig. 2a). From the lead-SNP region toward the *OsUCIP9* gene body, SNP diversity in *AUS* declined from levels similar to those in wild rice, and differentiation from *Indica* and the 2 *Japonica* groups increased (Fig. 2b–d). Wild rice maintained high diversity across this region, and its *F*_ST_ with *AUS* remained lower than that between *AUS* and the other cultivated groups. Across the full LD block, differentiation involving *AUS* and the wild-rice-to-*AUS* diversity ratio were not significantly above the corresponding background estimates for length-matched chromosome 4 intervals (empirical *P* = 0.129–0.836).

**Figure 2.**
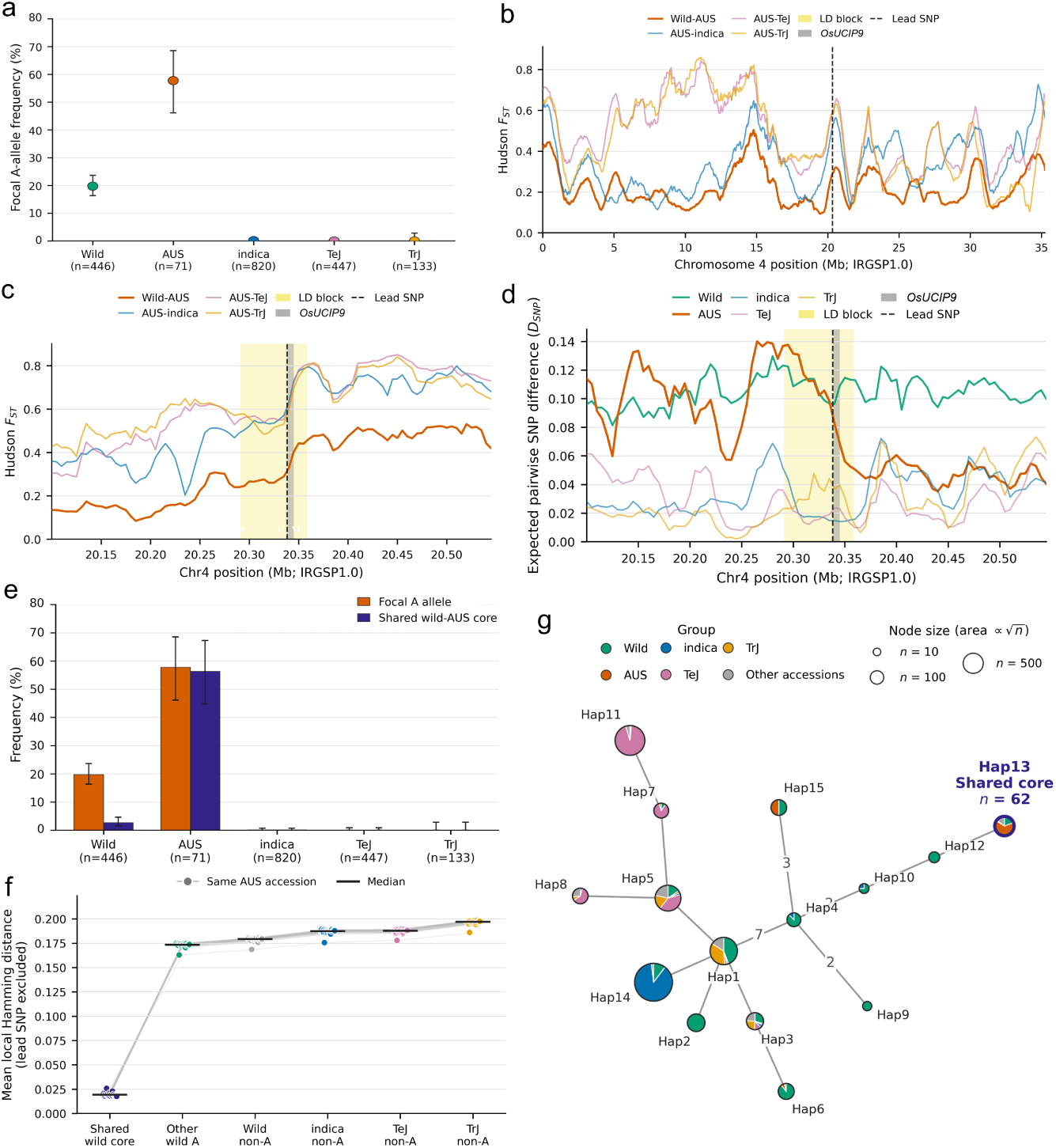
Population differentiation and local haplotypes at the *OsUCIP9* locus. (a) Lead-SNP A-state frequencies. (b, c) Chromosome-wide and local Hudson *F*_ST_ profiles. (d) Local SNP diversity. (e) Frequencies of the lead A state and core haplotype. Error bars in a and e show 95% Wilson confidence intervals. (f) Local Hamming distances from *AUS* core-haplotype carriers to the indicated groups. (g) Minimum-spanning network of local 12-SNP haplotypes. Alt text: Frequency plots show enrichment of the lead SNP A state and core haplotype *Hap13*_ECOGEMS_ in *AUS*. Chromosomal and local profiles show differentiation between *AUS* and the other cultivated groups, alongside a local decline in *AUS* SNP diversity. Distance plots and a haplotype network place *AUS Hap13*_ECOGEMS_ carriers close to wild-rice *Hap13*_ECOGEMS_ carriers.

Of the 41 *AUS* accessions with the A state at the lead SNP, 40 carried the core haplotype *Hap13*_ECOGEMS_. It occurred in 56.3% of *AUS* (40/71) and 2.7% of wild rice (12/446). It occurred in 1 *Indica* accession and was absent from both *Japonica* groups (Fig. 2e). With the lead SNP excluded, the mean local Hamming distance between the 40 *AUS* carriers and wild *Hap13*_ECOGEMS_ carriers was 0.019, significantly lower than the mean distances to the 5 reference groups (0.173–0.197, all Bonferroni-adjusted *P* < 8.91 × 10^−8^, Fig. 2f). In the local haplotype network, *Hap13*_ECOGEMS_ differed by 1 marker from *Hap12*_ECOGEMS_, which occurred only in wild rice (Fig. 2g). The enrichment of this shared haplotype in *AUS* is consistent with its retention from wild rice during domestication.

### Alternative splicing produces distinct *OsUCIP9* transcripts with condition-dependent usage

*OsUCIP9* transcripts use alternative 3′ splice acceptors in the 5′ untranslated region (5′ UTR) and coding sequence (Fig. 3a). The long transcripts X1 and X2 differ by 39 nt in the 5′ UTR and both encode a 556-amino-acid protein. The annotated short transcript X3 encodes a 363-amino-acid protein. 2 PacBio circular consensus sequencing (CCS) reads and 28 uniquely mapped RNA-seq splice-junction reads from 14 short-read libraries across 4 projects support an unannotated 3′ acceptor 6 nt downstream of the annotated X3 coding-region acceptor. We designate the transcript model using this acceptor ΔPQ. The 6-nt difference shortens the open reading frame without a frameshift and yields a predicted 361-amino-acid protein lacking Pro262–Gln263.

**Figure 3.**
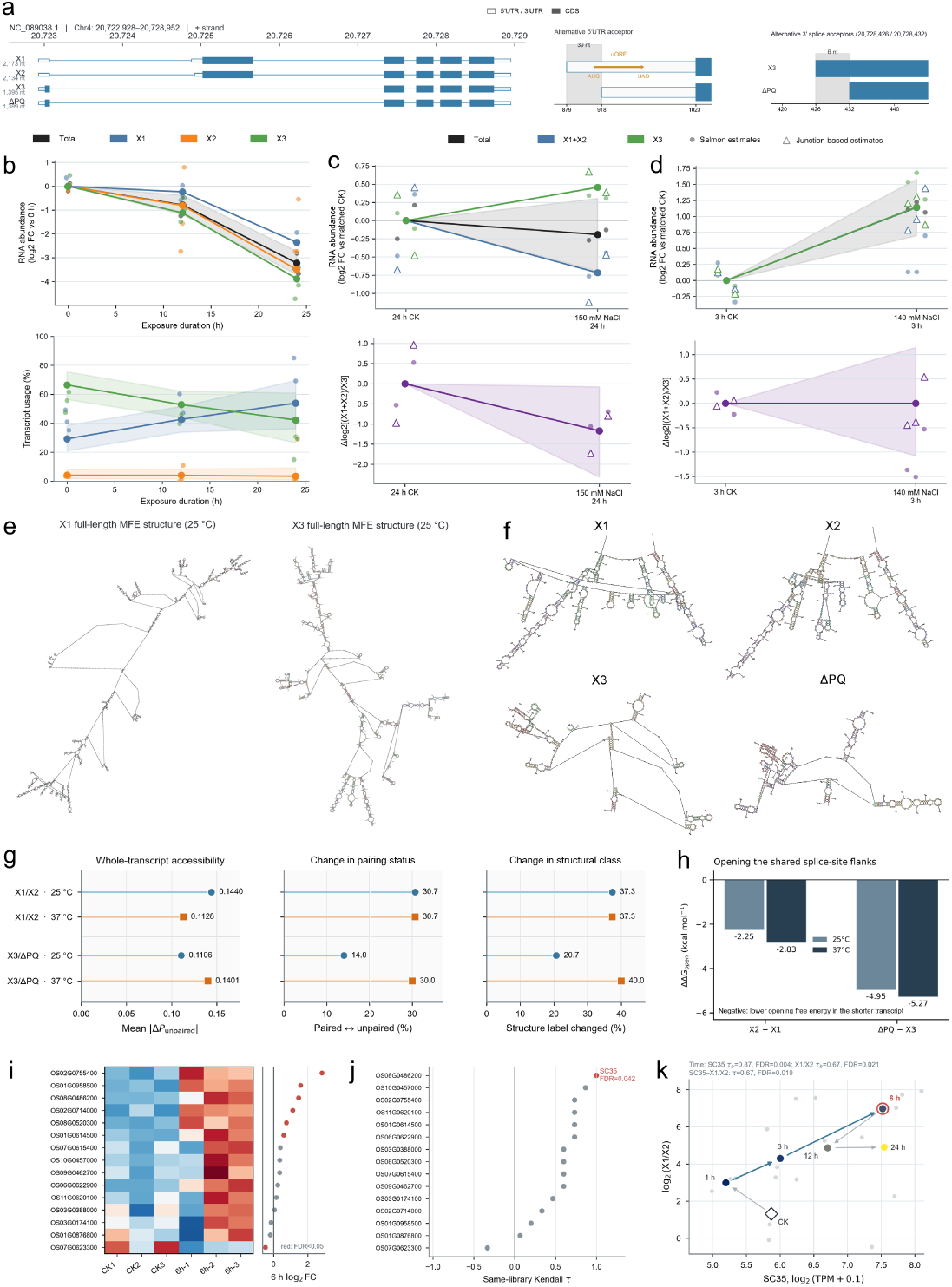
**Transcript architecture, condition-dependent usage and predicted RNA structures of *OsUCIP9*** (a) Transcript models and alternative splice sites. (b–d) Transcript abundance and usage in P5 leaves, P9 leaves, and P6 roots. Lines and large points show posterior medians, with 94% credible intervals shaded. (e, f) Predicted full-length and local RNA structures. (g) Differences in RNA accessibility and splice-adjacent structure. (h) Opening free-energy differences at shared splice-site flanks. (i, j) Candidate RNA-binding protein expression and correlations with the X1/X2 log ratio in P7 shoots. (k) Joint time course of *SC35* expression and the X1/X2 log ratio. Alt text: The transcript models differ by 39 nucleotides in the 5′ untranslated region and by 6 nucleotides in the coding sequence. Leaf datasets show opposite shifts in long- and short-transcript usage, whereas roots show coordinated abundance increases. RNA structure plots show differences in base pairing and opening free energy. Expression and correlation plots highlight an early association between *SC35* expression and the X1/X2 log ratio.

Long- and short-transcript usage shifted in opposite directions in the 2 leaf datasets (Fig. 3b, c). In P5 leaves, the abundances of X1, X2, and X3 were lower after 24 h at 200 mmol L^−1^ NaCl than in the untreated 0-h samples. X1 declined the least and increased in relative usage from 29.23% to 53.89% as X3 usage fell. In P9 leaves after 24 h at 150 mmol L^−1^ NaCl, the long transcripts (X1+X2) declined relative to X3 compared with time-matched controls. The log_2_ change in their abundance ratio was −1.168 (94% credible interval, −2.316 to −0.077). In P6 roots after 3 h at 140 mmol L^−1^ NaCl, total *OsUCIP9* RNA and the long- and short-transcript abundances were each about 2.2 times those of time-matched controls, with little change in their relative usage (Fig. 3d).

The X1-specific 39-nt 5′ UTR segment contained the initiation codon of an additional candidate uORF. Predicted full-length and local RNA structures differed in stem–loop organization and base pairing (Fig. 3e, f), including unpaired probabilities and pairing states at shared nucleotide positions (Fig. 3g). At 25 °C, the predicted increase in ensemble free energy when 20 shared splice-flanking nucleotides were simultaneously constrained to remain unpaired was 2.25 kcal mol^−1^ lower in X2 than in X1 and 4.95 kcal mol^−1^ lower in ΔPQ than in X3. Both differences retained the same direction at 37 °C (Fig. 3h).

The same X1-specific 39-nt segment contained predicted recognition motifs for 15 expressed candidate RBPs. Expression of *SC35* (OS08G0486200) in P7 shoots was significantly higher after 6 h at 200 mmol L^−1^ NaCl than in untreated 0-h samples (BH-adjusted *P* = 4.46 × 10^−4^) (Fig. 3i). Across these 6 libraries, *SC35* was the only candidate gene whose expression was significantly correlated with the X1/X2 log ratio after BH correction across candidates (Kendall’s *τ* = 1.00, BH-adjusted *P* = 0.042; Fig. 3j). *SC35* expression and the X1/X2 log ratio rose together over 1–6 h and their positive correlation was significant across the 9 libraries collected at 1, 3, and 6 h (Kendall’s *τ*_b_ = 0.67, BH-adjusted *P* = 0.019; Fig. 3k). By 12 and 24 h, the log ratio had fallen below its 6-h level, whereas *SC35* expression remained high.

### OsUCIP9 isoforms differ in predicted protein architecture and local dynamics

The long protein isoform encoded by X1 and X2 and the short isoform encoded by X3 shared a predicted α/β-hydrolase-like core but differed at the N terminus (Fig. 4a). The long isoform had a predominantly hydrophilic extension that included a predicted intrinsically disordered region at residues 1–188. FuzDrop predicted a higher probability of spontaneous liquid–liquid phase separation for the long isoform than for the short isoform (0.9874 versus 0.2872; Fig. 4b). The short isoform had a predicted cleavable signal peptide, with cleavage between residues 38 and 39 (Fig. 4c). The corresponding hydrophobic segment lay within the long isoform and near the N terminus of the short isoform (Fig. 4d). Structural models retained the shared hydrolase-like core, while ΔPQ differed from X3 in the backbone and side-chain arrangement around the Pro262–Gln263 deletion (Fig. 4e, f).

**Figure 4.**
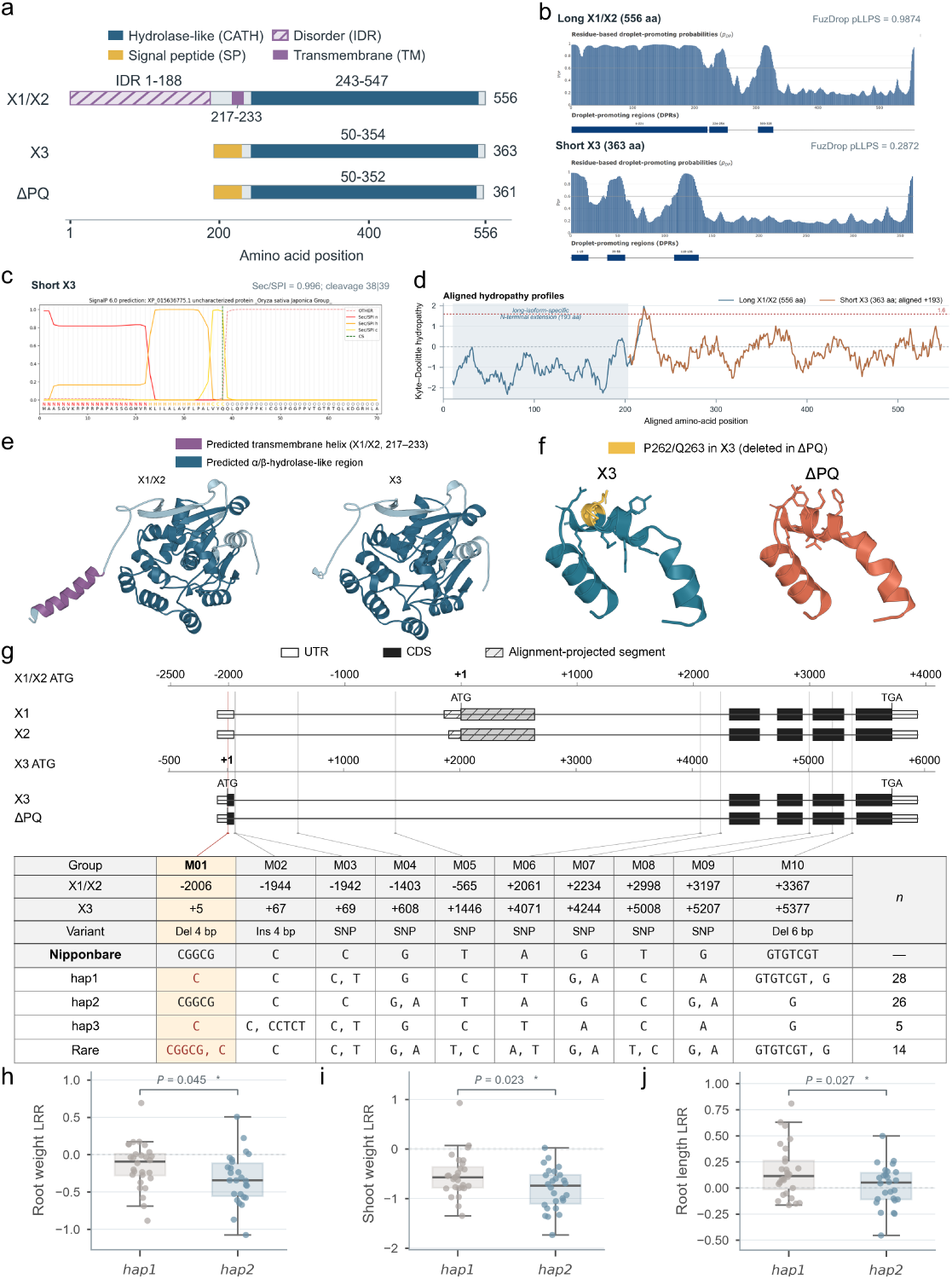
Predicted OsUCIP9 protein features and salt responses of haplotype groups (a–d) Predicted protein architecture, phase-separation propensity, X3 signal peptide, and aligned hydropathy. (e) Predicted mature X3 and the aligned X1/X2 region. (f) Local structures around the Pro–Gln deletion. (g) Haplotype profiles and marker positions relative to each translation start site. Commas separate alleles within a group. (h–j) Salt-response log ratios for root weight, shoot weight, and root length in *Hap1*_3K_ and *Hap2*_3K_. Alt text: Protein diagrams compare the long X1/X2 product with short X3 and candidate ΔPQ products. Predictions show an extended disordered region and internal membrane segment in the long protein and a signal peptide in X3. Local structural models show the Pro–Gln deletion. Marker profiles locate M01 in different transcript contexts; boxplots compare growth responses between *Hap1*_3K_ and *Hap2*_3K_.

**Figure 5.**
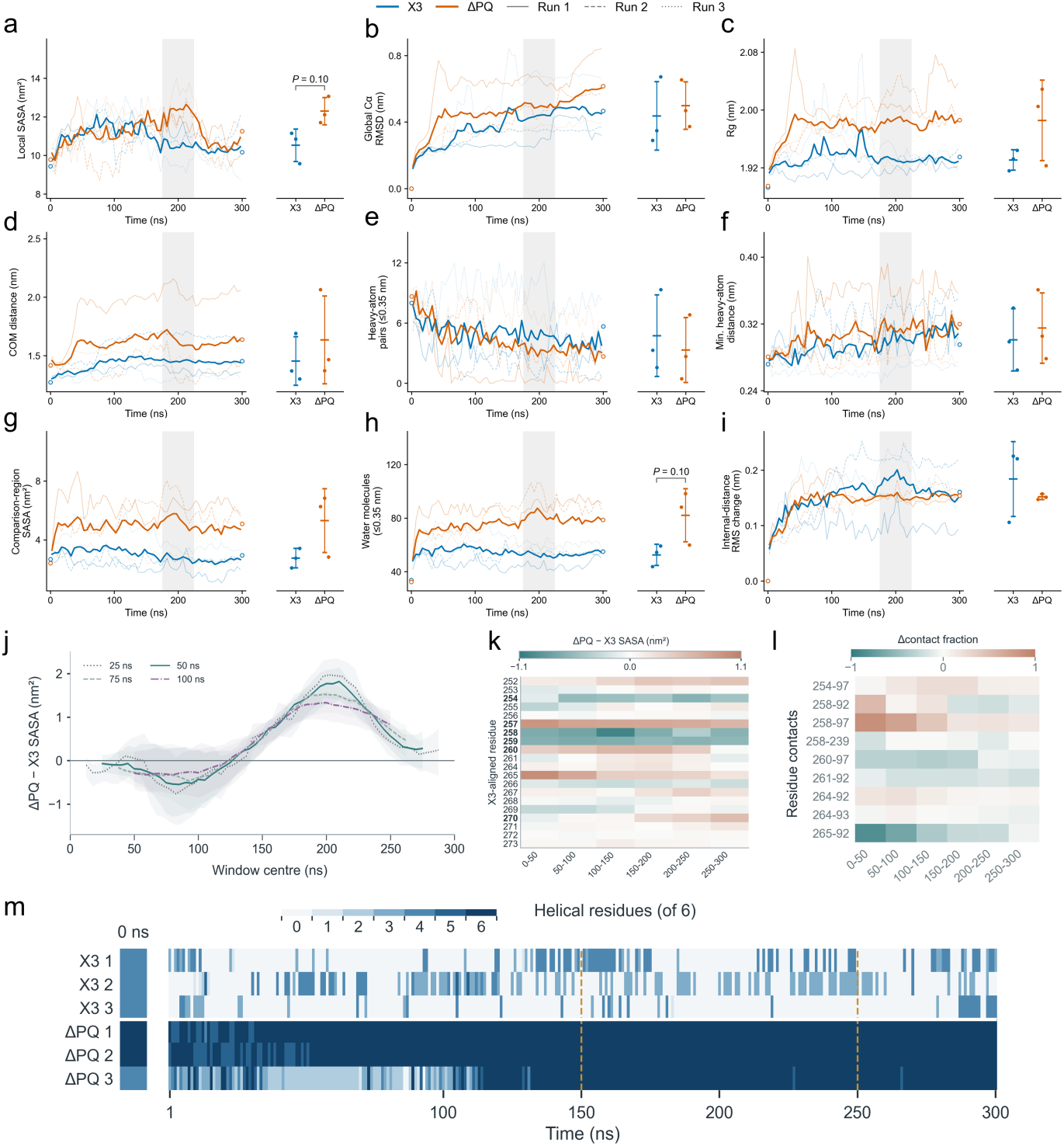
Molecular dynamics simulations of OsUCIP9 X3 and ΔPQ (a–i) Structural dynamics and pocket hydration. Thick lines show isoform means. Side plots summarize 175–225 ns with one dot per trajectory and bars showing mean ± SD. Panels d–f compare local residues with the rest of the shared pocket. (j) Moving-window differences in local SASA, with leave-one-trajectory-out ranges shaded. (k, l) Residue SASA and contact-occupancy differences. Panel l includes contacts with ≥20% mean occupancy in either isoform in at least one interval. Differences in j–l are ΔPQ minus X3. (m) Local helix counts by trajectory. Alt text: Time-series plots compare 3 molecular dynamics trajectories for each mature X3 and ΔPQ model. Local solvent exposure separates near 200 nanoseconds and later converges, while other plots show differences in hydration and local contacts. Moving-window contrasts and residue heatmaps display the timing of these changes. A secondary-structure heatmap shows higher helical-residue counts in ΔPQ.

The 4-bp deletion M01 (CGGCG>C) in the rice genomic data lies in the 5′ UTR of X1 and X2 and in the coding sequence of X3 and ΔPQ (Fig. 4g). The deletion shifts the reading frame in the short transcripts, introducing a premature stop at codon 5, and leaves the main coding sequence of the long transcripts intact. A Dular circular consensus read (SRR12057542, m54124_180529_094008/15008338/ccs) carried the M01 deletion and spanned the X3 splice junctions. Among *AUS Hap13*_ECOGEMS_ carriers with a reference or deletion genotype call at M01, 16 of 17 carried the deletion (RiceVarMap v2.0 marker vg0420339017). Among 73 *AUS*/*Boro* accessions, *Hap1*_3K_ (*n* = 28) and *Hap2*_3K_ (*n* = 26), the 2 largest haplotype groups, carried the deletion and reference allele at M01, respectively. Log response ratios for root weight, shoot weight, and root length were lower in *Hap2*_3K_ than in *Hap1*_3K_, with all 3 differences significant at the nominal 0.05 level (Fig. 4h–j).

MD simulations of the mature X3 and ΔPQ models showed a transient increase in local solvent exposure in ΔPQ relative to X3. Across 3 independent 300-ns trajectories per protein, the mean SASA of 20 homologous local residues was similar during 100–150 ns. Near 200 ns, X3 SASA decreased as ΔPQ SASA increased, and the gap narrowed after 250 ns (Fig. 5a). In the exploratory [175, 225) ns window, mean local SASA was 12.30 nm^2^ in ΔPQ and 10.53 nm^2^ in X3 (difference, 1.77 nm^2^; unadjusted permutation *P* = 0.10). The mean difference over the prespecified 150–300-ns window was 0.98 nm^2^; none of the 6 trajectory-level endpoints reached the BH-adjusted significance threshold (adjusted *P* = 0.60–0.70).

Global C_α_ root-mean-square deviation ranges overlapped, while ΔPQ had a larger mean radius of gyration (Fig. 5b, c). In the exploratory window, ΔPQ had a greater center-of-mass distance between the local residue set and the shared predicted pocket residues outside this set, fewer heavy-atom pairs within 0.35 nm between the 2 sets, and a greater minimum heavy-atom distance (Fig. 5d–f). The shared predicted pocket remained more solvent exposed and had more water molecules within 0.35 nm in ΔPQ after the local SASA difference narrowed (Fig. 5g, h). In the exploratory window, the root-mean-square change in internal local C_α_ distances relative to each trajectory’s initial frame was smaller in ΔPQ (Fig. 5i).

The local SASA difference near 200 ns persisted across 25–100-ns moving windows and when 1 trajectory was omitted at a time (Fig. 5j). At the residue level, ΔPQ remained less exposed at R258 and more exposed at Y270 than X3. Between 100–150 and 150–250 ns, the R258 exposure difference narrowed while the Y270 difference widened (X3-aligned numbering; Fig. 5k). Mean R258–D92 contact occupancy was higher in ΔPQ before 150 ns and lower thereafter (Fig. 5l). Higher helical-residue counts in ΔPQ at positions 255–260 were already present in the initial frames and persisted after the local exposure gap narrowed (Fig. 5m).

## Discussion

Within *AUS*, the salt-tolerance-associated A allele of the chromosome 4 lead SNP occurred predominantly on *Hap13*_ECOGEMS_, a background potentially retained from wild rice and enriched in *AUS* (Figs. 1, 2). The protein isoforms encoded by *OsUCIP9* share a hydrolase-like core and differ at the N terminus (Fig. 4a). Splicing can change membrane localization and physiological function or redirect the same enzymatic reaction to another compartment (Remy et al. 2013; Linnenbrügger et al. 2022). Predicted long-form membrane anchoring and short-form signal-peptide processing could therefore redistribute hydrolytic activity as salt stress redistributes transcripts (Fig. 3b–d). The hydrophilic, disordered N terminus of the long form also has concentration-dependent assembly potential (Fig. 4b). Multivalent weak interactions within disordered regions drive condensation above a threshold concentration (Emenecker et al. 2021). Condensation is sensitive to osmolarity and molecular crowding, and hyperosmotic stress alone can trigger it (Wang et al. 2022; Wang Z et al. 2024). The long-form N terminus may thus directly sense salt-induced changes in the intracellular physicochemical environment. This concentration threshold could also amplify small changes in upstream regulation. X1 and X2 encode the same protein but differ in uORF configuration and base pairing upstream of the start codon (Fig. 3a, e–h). These leader features can repress or enhance translation of the same protein in response to environmental signals (Wiese et al. 2004; Remy et al. 2014). Under stress, ubiquitin-dependent degradation regulates splicing-factor abundance (Liu et al. 2025), consistent with persistently high *SC35* transcript levels despite the later decline in the X1/X2 ratio (Fig. 3k). OsUCIP9 was also identified in a yeast two-hybrid screen as an interactor of a ubiquitin-conjugating enzyme (Liu et al. 2021), suggesting similar control over its turnover. Condensates can stabilize specific mRNAs and amplify transcriptional output, and natural variation affecting these processes has been associated with stress tolerance (Hu et al. 2024; Wang H et al. 2024). Assembly of membrane-associated disordered regions within nanodomains can, in turn, concentrate partner proteins (Ma et al. 2022). Predicted topology places the long-form N terminus in the cytoplasm and the hydrolase-like core on the opposite side of the membrane. Cytoplasmic assembly could thus translate intracellular salt signals into the spatial organization of hydrolytic activity across the membrane.

The open reading frame of the candidate ΔPQ transcript is 6 nt shorter than that of the annotated short transcript X3. RNA structure predictions indicate that ΔPQ has a lower opening free energy than X3 for shared bases flanking the splice site (Fig. 3h). Local RNA accessibility at splice and polyadenylation sites is associated with RBP occupancy (Gosai et al. 2015). This splice difference may change the accessibility of the mature ΔPQ transcript and its interactions with RBPs. In the mature ΔPQ protein, the loop adjacent to the deletion is near the predicted pocket shared by the 2 short isoforms. In the simulations, the loop contained more helical residues in ΔPQ than in X3. Y270 was more exposed and R258 was less exposed in ΔPQ. Hydration differences near the predicted pocket persisted after the local solvent-exposure difference narrowed (Fig. 5). Movement of the helix at the pocket entrance and the surface chemistry of the entrance can influence substrate positioning and hydrolytic efficiency. Rearrangement of active-site water can affect product release (Palayam et al. 2024; Kim JK et al. 2025). Changes in ΔPQ transcript accessibility could influence production of the short isoform. Local structural changes near the predicted pocket could affect substrate selectivity of the ΔPQ protein. *OsUCIP9* is expressed in outer root tissues during formation of the barrier to radial oxygen loss (Shiono et al. 2014). Root suberin barriers restrict sodium entry and improve salt tolerance (Ranathunge et al. 2011; Kim Y et al. 2025). Local suberin degradation is required for lateral root emergence (Ursache et al. 2021). Alternative splicing of the short transcripts could modulate local hydrolysis and thereby affect the balance between sodium restriction and lateral root development.

Most genotyped *AUS Hap13*_ECOGEMS_ carriers carried the M01 deletion. The deletion introduces a premature stop codon in the open reading frame of X3 and ΔPQ and falls in the 5′ leader of X1 and X2 (Fig. 4g). A long read from the *AUS* cultivar Dular carries the deletion and spans X3 splice junctions. Premature termination codons and uORFs that overlap the main start codon can both target transcripts for nonsense-mediated decay, coupling splicing to RNA abundance (Kalyna et al. 2012). Such leader changes may also influence translation of the long form. Variant effects depend on the expression of the transcripts in which they occur (Cummings et al. 2020). If salt stress shifts the relative abundance of long and short transcripts in this background, production and assembly of the long form could become the main determinants of its functional response. If short-form loss limits barrier erosion while the anchored long form retains local hydrolysis (Fig. 6), this would be consistent with the observed phenotypic differences. The *Hap1*_3K_ group showed better growth retention under salt stress (Fig. 4h–j), and the lead-SNP A_HDRA 6.4_ group had higher STS (Fig. 1h). Variants affecting splice products can become differentiated among rice populations under selection (Yu et al. 2018). Regulatory and coding variants can jointly determine stress tolerance at the same locus (Xu et al. 2020). Pre-existing wild-rice variation can contribute progressively to environmental adaptation in cultivated populations during domestication (Li et al. 2021; Jing et al. 2023). *OsUCIP9* may thus act as a regulatory node in the salt response. The *Hap13*_ECOGEMS_ background shared between *AUS* and wild rice may have been retained during domestication. Variants it carries could contribute to salt adaptation by changing the functions of *OsUCIP9* splice products.

**Figure 6.**
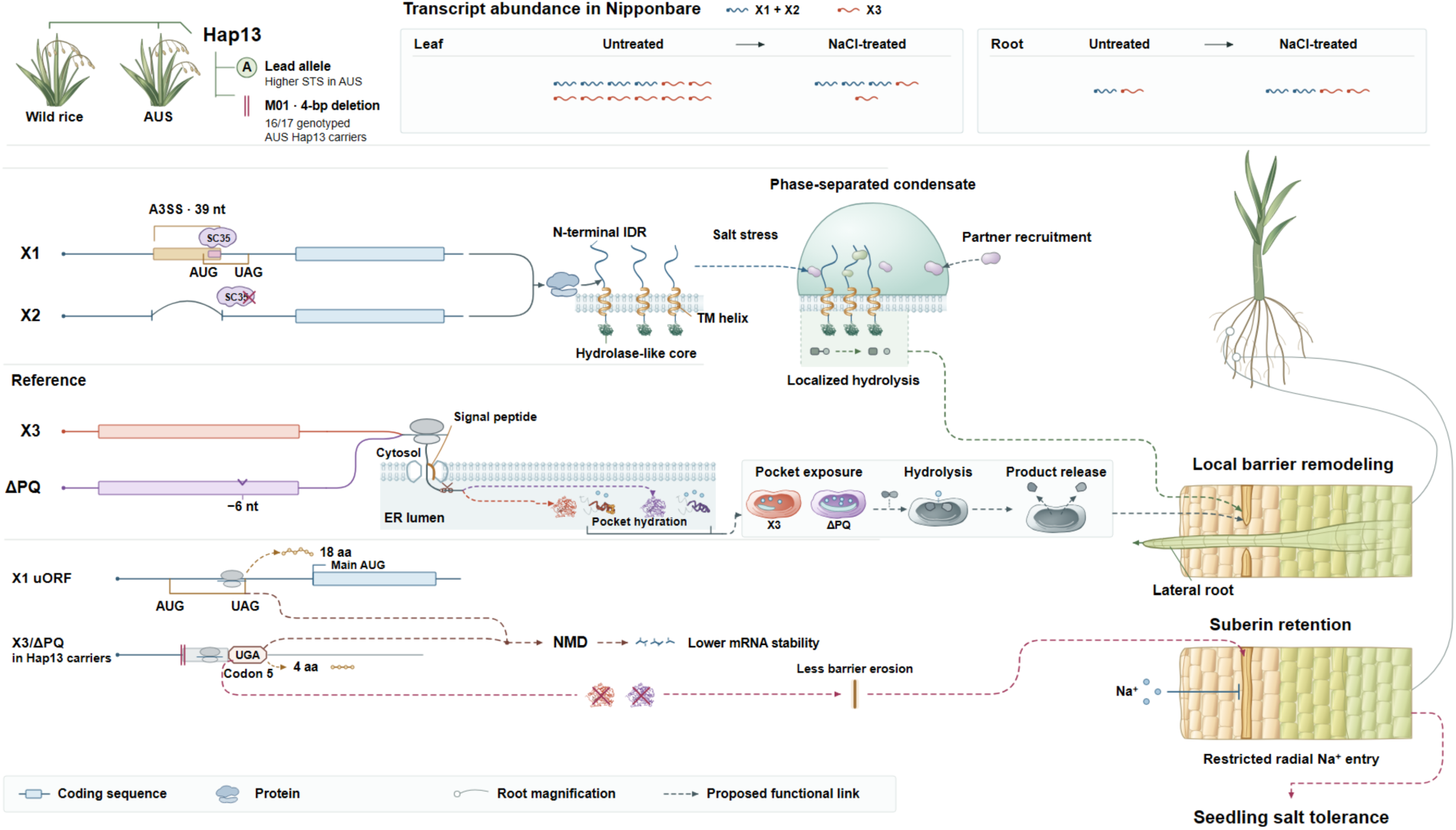
Working model linking *OsUCIP9* splice variants to root-barrier responses under salt stress. The schematic relates wild–*AUS* haplotype sharing and salt-responsive transcript usage to local barrier remodeling and suberin retention. The Nipponbare transcript symbols summarize leaf and root responses in Fig. 3b and d. Alt text: A working model links Hap13 and salt-responsive transcript abundance to OsUCIP9 splice variants. X1 and X2 encode a common membrane-anchored protein. X3 and ΔPQ differ in hydration around a shared candidate pocket. The root cutaways contrast a local opening for lateral root emergence with an intact suberin barrier that restricts sodium entry.

## Conclusion

Natural variation at *OsUCIP9* may give salt-responsive shifts in transcript usage different functional consequences across genetic backgrounds, because M01 introduces a premature stop codon into the short-form open reading frame while leaving the main coding sequence of the long form intact, potentially shifting the effects of splicing toward long-form production and membrane-associated assembly. Cytoplasmic N-terminal assembly and membrane anchoring of the long form could spatially organize hydrolytic activity, whereas local structural variation within the short forms could alter substrate recognition; changes in short-form production and substrate selectivity could therefore have distinct effects on the trade-off between maintaining root barriers that restrict sodium entry and permitting the local hydrolysis required for root development. The *Hap13*_ECOGEMS_ background shared by wild rice and *AUS* may have persisted during domestication. Variants that change the coding capacity of short transcripts could affect the hydrolytic response to salt stress and contribute to salt-adaptive differentiation.

## Data availability

HDRA 6.4 genotypes are available from the <u>Rice Diversity PLINK bundle</u> and under NCBI GEO accession <u>GSE71553</u> (McCouch et al. 2016). ECOGEMS genotypes are available from the <u>ECOGEMS data repository</u> (Yao et al. 2019). The 3,000 Rice Genomes Project genotypes are available through <u>SNP-Seek</u> (Wang et al. 2018), with underlying reads under ENA accession <u>PRJEB6180</u>. Bangladesh-176 phenotypes are in Table S3 of Alam et al. (2021). M01 calls are available in <u>RiceVarMap v2.0</u> (Zhao et al. 2021).

Supplementary Table 1 contains the phenotype records. Its GWAS_materials worksheet lists Cornell accession identifiers for lookup in the public HDRA data. Supplementary Table 2 provides sequencing run accessions, short-read treatment and sampling metadata, and the circular consensus reads supporting the alternative splice junction.

Supplementary File 1 provides additional methods. Supplementary File 2 presents the supporting population analyses (Supplementary Figures 1–8).

The HapMap genotype subset (276 HDRA assay records and 404,838 GWAS markers), code and settings for population trajectory scoring and molecular dynamics analysis, and equilibration seeds for the six molecular dynamics simulations were submitted to GSA figshare.

## Acknowledgments

We thank the U.S. National Plant Germplasm System for providing some of the plant material.

The authors used OpenAI Codex (OpenAI) to assist with writing analysis code, creating data visualizations, and drawing the working-model schematic in Figure 6.

## Author contributions

Jingwen Wang: Conceptualization, Methodology, Investigation, Data Curation, Validation, Software, Formal Analysis, Visualization, Writing – Original Draft

Ming Gao: Data Curation, Software, Formal Analysis, Visualization

Yue Dong: Conceptualization, Methodology, Investigation, Supervision

Bi Zhang: Investigation

Yiheng Zhang: Investigation

Kairong Duan: Investigation

Songrui Liu: Investigation

Hao Xu: Investigation

Donghua Ma: Investigation

Zilan Jiao: Investigation

Min Chen: Investigation

Lei Tian: Conceptualization, Methodology, Resources, Supervision, Project Administration, Funding Acquisition, Writing – Review & Editing

## Literature cited

1. Abraham MJ et al. 2015. GROMACS: High performance molecular simulations through multi-level parallelism from laptops to supercomputers. SoftwareX. 1–2:19–25. 10.1016/j.softx.2015.06.001.

2. Alam MNU, Jewel GMNA, Azim T, Seraj ZI. 2021. Novel QTLs for salinity tolerance revealed by genome-wide association studies of biomass, chlorophyll and tissue ion content in 176 rice landraces from Bangladesh. PLoS One. 16(11):e0259456. 10.1371/journal.pone.0259456.

3. Benjamini Y, Hochberg Y. 1995. Controlling the False Discovery Rate: a Practical and Powerful Approach to Multiple Testing. J R Stat Soc Ser B. 57(1):289–300. 10.1111/j.2517-6161.1995.tb02031.x.

4. Bernhart SH, Hofacker IL, Stadler PF. 2006. Local RNA base pairing probabilities in large sequences. Bioinformatics. 22(5):614–615. 10.1093/bioinformatics/btk014.

5. Bhatia G, Patterson N, Sankararaman S, Price AL. 2013. Estimating and interpreting FST: The impact of rare variants. Genome Res. 23(9):1514–1521. 10.1101/gr.154831.113.

6. Chang CC et al. 2015. Second-generation PLINK: rising to the challenge of larger and richer datasets. GigaScience. 4(1):7. 10.1186/s13742-015-0047-8.

7. Chen M et al. 2026. Morpho-physiological responses and adaptive strategies of rice germplasm accessions from different subspecies under salt stress. Sci Agric Sin. 59(4):705–722. 10.3864/j.issn.0578-1752.2026.04.001.

8. Cinelli C, Hazlett C. 2020. Making sense of sensitivity: extending omitted variable bias. J R Stat Soc Series B Stat Methodol. 82(1):39–67. 10.1111/rssb.12348.

9. Cummings BB et al. 2020. Transcript expression-aware annotation improves rare variant interpretation. Nature. 581(7809):452–458. 10.1038/s41586-020-2329-2.

10. Dempster AP, Laird NM, Rubin DB. 1977. Maximum likelihood from incomplete data via the EM algorithm. J R Stat Soc Ser B. 39(1):1–22. 10.1111/j.2517-6161.1977.tb01600.x.

11. Deng P et al. 2022. Transcriptional repressor RST1 controls salt tolerance and grain yield in rice by regulating gene expression of asparagine synthetase. Proc Natl Acad Sci USA. 119(50):e2210338119. 10.1073/pnas.2210338119.

12. Duan K et al. 2025. Abscisic acid and jasmonic acid crosstalk regulates seedling salt tolerance in rice varieties with different salinity tolerances. Crop Sci. 65(6):e70210. 10.1002/csc2.70210.

13. Efron B. 1979. Bootstrap Methods: Another Look at the Jackknife. Ann Statist. 7(1):1–26. 10.1214/aos/1176344552.

14. Emenecker RJ, Holehouse AS, Strader LC. 2021. Biological phase separation and biomolecular condensates in plants. Annu Rev Plant Biol. 72(1):17–46. 10.1146/annurev-arplant-081720-015238.

15. Ethier SN, Griffiths RC. 1993. The transition function of a Fleming–Viot process. Ann Probab. 21(3):1571–1590. 10.1214/aop/1176989131.

16. Gosai SJ et al. 2015. Global analysis of the RNA-protein interaction and RNA secondary structure landscapes of the Arabidopsis nucleus. Mol Cell. 57(2):376–388. 10.1016/j.molcel.2014.12.004.

17. Hardenberg M, Horvath A, Ambrus V, Fuxreiter M, Vendruscolo M. 2020. Widespread occurrence of the droplet state of proteins in the human proteome. Proc Natl Acad Sci USA. 117(52):33254–33262. 10.1073/pnas.2007670117.

18. Hollingsworth SA, Dror RO. 2018. Molecular dynamics simulation for all. Neuron. 99(6):1129–1143. 10.1016/j.neuron.2018.08.011.

19. Hu D et al. 2024. The OsSRO1c-OsDREB2B complex undergoes protein phase transition to enhance cold tolerance in rice. Mol Plant. 17(10):1520–1538. 10.1016/j.molp.2024.08.006.

20. Jing C-Y et al. 2023. Multiple domestications of Asian rice. Nat Plants. 9(8):1221–1235. 10.1038/s41477-023-01476-z.

21. Kabza M et al. 2024. Accurate long-read transcript discovery and quantification at single-cell, pseudo-bulk and bulk resolution with Isosceles. Nat Commun. 15(1):7316. 10.1038/s41467-024-51584-3.

22. Kalyna M et al. 2012. Alternative splicing and nonsense-mediated decay modulate expression of important regulatory genes in Arabidopsis. Nucleic Acids Res. 40(6):2454–2469. 10.1093/nar/gkr932.

23. Kawahara Y et al. 2013. Improvement of the *Oryza sativa* Nipponbare reference genome using next generation sequence and optical map data. Rice. 6(1):4. 10.1186/1939-8433-6-4.

24. Kim JK et al. 2025. Fast product release requires active-site water dynamics in carbonic anhydrase. Nat Commun. 16(1):4404. 10.1038/s41467-025-59645-x.

25. Kim Y et al. 2025. ONAC005 enhances salt stress tolerance by promoting suberin deposition in root endodermis. Plant J. 123(5):e70469. 10.1111/tpj.70469.

26. Kingman JFC. 1982. The coalescent. Stochastic Process Appl. 13(3):235–248. 10.1016/0304-4149(82)90011-4.

27. Krivák R, Hoksza D. 2018. P2Rank: machine learning based tool for rapid and accurate prediction of ligand binding sites from protein structure. J Cheminform. 10(1):39. 10.1186/s13321-018-0285-8.

28. Kyte J, Doolittle RF. 1982. A simple method for displaying the hydropathic character of a protein. J Mol Biol. 157(1):105– 132. 10.1016/0022-2836(82)90515-0.

29. Letunic I, Bork P. 2024. Interactive Tree of Life (iTOL) v6: recent updates to the phylogenetic tree display and annotation tool. Nucleic Acids Res. 52(W1):W78–W82. 10.1093/nar/gkae268.

30. Li J et al. 2021. Stepwise selection of natural variations at CTB2 and CTB4a improves cold adaptation during domestication of japonica rice. New Phytol. 231(3):1056–1072. 10.1111/nph.17407.

31. Li N, Stephens M. 2003. Modeling linkage disequilibrium and identifying recombination hotspots using single-nucleotide polymorphism data. Genetics. 165(4):2213–2233. 10.1093/genetics/165.4.2213.

32. Lin Z et al. 2023. Evolutionary-scale prediction of atomic-level protein structure with a language model. Science. 379(6637):1123–1130. 10.1126/science.ade2574.

33. Linnenbrügger L et al. 2022. Alternative splicing of Arabidopsis G6PD5 recruits NADPH-producing OPPP reactions to the endoplasmic reticulum. Front Plant Sci. 13:909624. 10.3389/fpls.2022.909624.

34. Liu X et al. 2020. The trihelix transcription factor OsGTγ-2 is involved adaption to salt stress in rice. Plant Mol Biol. 103(4–5):545–560. 10.1007/s11103-020-01010-1.

35. Liu X et al. 2021. Rice ubiquitin-conjugating enzyme OsUBC26 is essential for immunity to the blast fungus *Magnaporthe oryzae*. Mol Plant Pathol. 22(12):1613–1623. 10.1111/mpp.13132.

36. Liu X et al. 2025. SC35-mediated bZIP49 splicing regulates K^+^ channel AKT1 for salt stress adaptation in poplar. Nat Commun. 16(1):7266. 10.1038/s41467-025-62448-9.

37. Lorenz R et al. 2011. ViennaRNA Package 2.0. Algorithms Mol Biol. 6(1):26. 10.1186/1748-7188-6-26.

38. Love MI, Huber W, Anders S. 2014. Moderated estimation of fold change and dispersion for RNA-seq data with DESeq2. Genome Biol. 15(12):550. 10.1186/s13059-014-0550-8.

39. Luo Y et al. 2019. Genome-wide analysis of the rice J-protein family: identification, genomic organization, and expression profiles under multiple stresses. 3 Biotech. 9(10):358. 10.1007/s13205-019-1880-8.

40. Lv Y et al. 2022. Combining GWAS, genome-wide domestication and a transcriptomic analysis reveals the loci and natural alleles of salt tolerance in rice (*Oryza sativa* L.). Front Plant Sci. 13:912637. 10.3389/fpls.2022.912637.

41. Ma X et al. 2016. Genome-wide association study for plant height and grain yield in rice under contrasting moisture regimes. Front Plant Sci. 7:1801. 10.3389/fpls.2016.01801.

42. Ma Z et al. 2022. Membrane nanodomains modulate formin condensation for actin remodeling in Arabidopsis innate immune responses. Plant Cell. 34(1):374–394. 10.1093/plcell/koab261.

43. McCouch SR et al. 2016. Open access resources for genome-wide association mapping in rice. Nat Commun. 7(1):10532. 10.1038/ncomms10532.

44. Nowicka M, Robinson MD. 2016. DRIMSeq: a Dirichlet-multinomial framework for multivariate count outcomes in genomics. F1000Research. 5:1356. 10.12688/f1000research.8900.2.

45. O’Leary NA et al. 2016. Reference sequence (RefSeq) database at NCBI: current status, taxonomic expansion, and functional annotation. Nucleic Acids Res. 44(D1):D733–D745. 10.1093/nar/gkv1189.

46. Palayam M et al. 2024. Structural insights into strigolactone catabolism by carboxylesterases reveal a conserved conformational regulation. Nat Commun. 15(1):6500. 10.1038/s41467-024-50928-3.

47. Patro R, Duggal G, Love MI, Irizarry RA, Kingsford C. 2017. Salmon provides fast and bias-aware quantification of transcript expression. Nat Methods. 14(4):417–419. 10.1038/nmeth.4197.

48. Paysan-Lafosse T et al. 2023. InterPro in 2022. Nucleic Acids Res. 51(D1):D418–D427. 10.1093/nar/gkac993.

49. Pers TH et al. 2015. Biological interpretation of genome-wide association studies using predicted gene functions. Nat Commun. 6:5890. 10.1038/ncomms6890.

50. Price MN, Dehal PS, Arkin AP. 2010. FastTree 2 – Approximately Maximum-Likelihood Trees for Large Alignments. PLoS One. 5(3):e9490. 10.1371/journal.pone.0009490.

51. Qi T et al. 2022. Genetic control of RNA splicing and its distinct role in complex trait variation. Nat Genet. 54(9):1355– 1363. 10.1038/s41588-022-01154-4.

52. Qian Q et al. 2025. Comprehensive profiling of the epitranscriptome and translatome in rice seedlings under salt stress. Plant Physiol. 199(2):kiaf481. 10.1093/plphys/kiaf481.

53. Ranathunge K, Lin J, Steudle E, Schreiber L. 2011. Stagnant deoxygenated growth enhances root suberization and lignifications, but differentially affects water and NaCl permeabilities in rice (*Oryza sativa* L.) roots. Plant Cell Environ. 34(8):1223–1240. 10.1111/j.1365-3040.2011.02318.x.

54. Ray D et al. 2013. A compendium of RNA-binding motifs for decoding gene regulation. Nature. 499(7457):172–177. 10.1038/nature12311.

55. Remy E et al. 2013. A major facilitator superfamily transporter plays a dual role in polar auxin transport and drought stress tolerance in Arabidopsis. Plant Cell. 25(3):901–926. 10.1105/tpc.113.110353.

56. Remy E et al. 2014. Intron retention in the 5′UTR of the novel ZIF2 transporter enhances translation to promote zinc tolerance in Arabidopsis. PLoS Genet. 10(5):e1004375. 10.1371/journal.pgen.1004375.

57. Schaarschmidt S et al. 2020. Utilizing PacBio Iso-Seq for novel transcript and gene discovery of abiotic stress responses in *Oryza sativa* L. Int J Mol Sci. 21(21):8148. 10.3390/ijms21218148.

58. Schatz MC et al. 2014. Whole genome de novo assemblies of three divergent strains of rice, *Oryza sativa*, document novel gene space of aus and indica. Genome Biol. 15(11):506. 10.1186/s13059-014-0506-z.

59. Shin J-H, Blay S, McNeney B, Graham J. 2006. LDheatmap: An R Function for Graphical Display of Pairwise Linkage Disequilibria Between Single Nucleotide Polymorphisms. J Stat Softw. 16(Code Snippet 3):1–9. 10.18637/jss.v016.c03.

60. Shiono K et al. 2014. Microarray analysis of laser-microdissected tissues indicates the biosynthesis of suberin in the outer part of roots during formation of a barrier to radial oxygen loss in rice (*Oryza sativa*). J Exp Bot. 65(17):4795–4806. 10.1093/jxb/eru235.

61. Soneson C, Love MI, Robinson MD. 2016. Differential analyses for RNA-seq: transcript-level estimates improve gene-level inferences. F1000Research. 4:1521. 10.12688/f1000research.7563.2.

62. Srivastava A et al. 2020. Alignment and mapping methodology influence transcript abundance estimation. Genome Biol. 21(1):239. 10.1186/s13059-020-02151-8.

63. Steijger T et al. 2013. Assessment of transcript reconstruction methods for RNA-seq. Nat Methods. 10(12):1177–1184. 10.1038/nmeth.2714.

64. Sun W et al. 2026. Comparative Tiller-Bud Transcriptomics Analyses Reveal OsNAC4-Associated Regulation of Salt Tolerance and Tillering in Rice. Plant Cell Environ. 49(11):8540–8563. 10.1111/pce.70751.

65. Terwilliger TC et al. 2024. AlphaFold predictions are valuable hypotheses and accelerate but do not replace experimental structure determination. Nat Methods. 21(1):110–116. 10.1038/s41592-023-02087-4.

66. Teufel F et al. 2022. SignalP 6.0 predicts all five types of signal peptides using protein language models. Nat Biotechnol. 40(7):1023–1025. 10.1038/s41587-021-01156-3.

67. Tian L, Tan L, Liu F, Cai H, Sun C. 2011. Identification of quantitative trait loci associated with salt tolerance at seedling stage from *Oryza rufipogon*. J Genet Genomics. 38(12):593–601. 10.1016/j.jgg.2011.11.005.

68. Ursache R et al. 2021. GDSL-domain proteins have key roles in suberin polymerization and degradation. Nat Plants. 7(3):353–364. 10.1038/s41477-021-00862-9.

69. Van den Berge K, Soneson C, Robinson MD, Clement L. 2017. stageR: a general stage-wise method for controlling the gene-level false discovery rate in differential expression and differential transcript usage. Genome Biol. 18(1):151. 10.1186/s13059-017-1277-0.

70. van Zelm E, Zhang Y, Testerink C. 2020. Salt tolerance mechanisms of plants. Annu Rev Plant Biol. 71(1):403–433. 10.1146/annurev-arplant-050718-100005.

71. Wang B et al. 2022. Condensation of SEUSS promotes hyperosmotic stress tolerance in Arabidopsis. Nat Chem Biol. 18(12):1361–1369. 10.1038/s41589-022-01196-z.

72. Wang H et al. 2024. A double-stranded RNA binding protein enhances drought resistance via protein phase separation in rice. Nat Commun. 15(1):2514. 10.1038/s41467-024-46754-2.

73. Wang W et al. 2018. Genomic variation in 3,010 diverse accessions of Asian cultivated rice. Nature. 557(7703):43–49. 10.1038/s41586-018-0063-9.

74. Wang Z et al. 2024. A cytoplasmic osmosensing mechanism mediated by molecular crowding-sensitive DCP5. Science. 386(6721):eadk9067. 10.1126/science.adk9067.

75. Wayment-Steele HK et al. 2024. Predicting multiple conformations via sequence clustering and AlphaFold2. Nature. 625(7996):832–839. 10.1038/s41586-023-06832-9.

76. Wickham H. 2010. A Layered Grammar of Graphics. J Comput Graph Stat. 19(1):3–28. 10.1198/jcgs.2009.07098.

77. Wiese A, Elzinga N, Wobbes B, Smeekens S. 2004. A conserved upstream open reading frame mediates sucrose-induced repression of translation. Plant Cell. 16(7):1717–1729. 10.1105/tpc.019349.

78. Xing M et al. 2024. A wild rice CSSL population facilitated identification of salt tolerance genes and rice germplasm innovation. Physiol Plant. 176(2):e14301. 10.1111/ppl.14301.

79. Xu Y et al. 2020. Natural variations of SLG1 confer high-temperature tolerance in indica rice. Nat Commun. 11(1):5441. 10.1038/s41467-020-19320-9.

80. Yao W, Huang F, Zhang X, Tang J. 2019. ECOGEMS: efficient compression and retrieve of SNP data of 2058 rice accessions with integer sparse matrices. Bioinformatics. 35(20):4181–4183. 10.1093/bioinformatics/btz186.

81. Yin L et al. 2021. rMVP: A Memory-efficient, Visualization-enhanced, and Parallel-accelerated Tool for Genome-wide Association Study. Genomics Proteomics Bioinformatics. 19(4):619–628. 10.1016/j.gpb.2020.10.007.

82. Yu J et al. 2018. Alternative splicing of OsLG3b controls grain length and yield in japonica rice. Plant Biotechnol J. 16(9):1667–1678. 10.1111/pbi.12903.

83. Zhang H et al. 2024. Population-level exploration of alternative splicing and its unique role in controlling agronomic traits of rice. Plant Cell. 36(10):4372–4387. 10.1093/plcell/koae181.

84. Zhao H et al. 2021. An inferred functional impact map of genetic variants in rice. Mol Plant. 14(9):1584–1599. 10.1016/j.molp.2021.06.025.

85. Zheng D et al. 2019. Salt-Responsive Genes are Differentially Regulated at the Chromatin Levels Between Seedlings and Roots in Rice. Plant Cell Physiol. 60(8):1790–1803. 10.1093/pcp/pcz095.

86. Zhou Y et al. 2023. Pan-genome inversion index reveals evolutionary insights into the subpopulation structure of Asian rice. Nat Commun. 14(1):1567. 10.1038/s41467-023-37004-y.

